# PP2A inhibitor proteins CIP2A and PME1 as medulloblastoma oncoproteins and therapy targets

**DOI:** 10.64898/2026.11.30.770099

**Authors:** Shruti Bhardiya, Jaakko Lehtimäki, Nikhil Gupta, Riikka Huhtaniemi, Maria Gardberg, Minna Piipponen, Otto Kauko, Guillaume Jacquemet, Jukka Westermarck, Oxana V. Denisova

## Abstract

**Background:** Medulloblastoma (MB) is the most common malignant pediatric brain cancer type with no curative targeted therapies. Here, we modelled the therapeutic impact of targeting the PP2A inhibitor protein CIP2A in MB.

**Methods:** We combined database analyses, *in vitro* functional studies, xenograft models, and mass spectrometry proteomics.

**Results:** Analysis of public transcriptomic datasets revealed that high CIP2A expression was associated with poor prognosis across MB subtypes, whereas PME1, SET, and ARPP19 expression showed subtype-specific patterns. siRNA-mediated depletion of CIP2A, SET, and ARPP19 impaired MB colony formation on plastic, whereas PME1 depletion affected growth only under anchorage-independent conditions. PME1 knockout significantly prolonged survival in an intracranial MB xenograft model. Importantly, conditional CIP2A deletion in established tumors significantly inhibited tumor growth in both subcutaneous and intracranial xenograft models. Phosphoproteomics analyses revealed that CIP2A loss induces broad remodeling of tumor-cell signaling, including activation of immune-associated programs. Consistently, CIP2A-deficient tumors exhibited increased immune-cell infiltration in both mouse and zebrafish models.

**Conclusions:** Parallel to emerging CIP2A targeting strategies, these findings provide the first direct evidence for the potential of CIP2A targeting as an MB therapy approach impacting both tumor cell fitness and the tumor immune microenvironment.

**Key Points:**

- PP2A inhibitor proteins contribute to medulloblastoma tumor growth.
- CIP2A loss in established tumors suppresses its growth *in vivo*.
- CIP2A loss promotes immune infiltration and remodeling of tumor signaling.

**Importance of the Study:** This study identifies endogenous PP2A inhibitor proteins as important regulators of medulloblastoma progression and provides the first direct evidence supporting their therapeutic targeting. Conditional depletion of CIP2A in established tumors markedly suppresses tumor growth in both subcutaneous and intracranial xenograft models, highlighting CIP2A as a potential therapeutic vulnerability across molecular subgroups. Moreover, CIP2A loss remodels phosphorylation-dependent signaling and promotes immune-cell infiltration, revealing a previously unrecognized connection between CIP2A and the medulloblastoma immune microenvironment. These findings extend the relevance of emerging CIP2A targeting approaches beyond homologous recombination-deficient cancers and provide a rationale for testing CIP2A-directed therapies in medulloblastoma.

## Introduction

Central nervous system tumors are the second most common childhood malignancy and a leading cause of cancer-related mortality ^1^. Medulloblastoma (MB) is the most frequently diagnosed pediatric brain tumor, representing 20% of childhood intracranial embryonal tumors. Molecular classification has established four major MB groups, Wingless (WNT), Sonic Hedgehog (SHH), Group 3, and Group 4, each comprising multiple molecular subtypes with distinct biological characteristics, clinical outcomes, and responses to therapy ^2^. Current standard-of-care treatment consists of maximal surgical resection followed by high-dose cytotoxic chemotherapy and craniospinal irradiation. Although this multimodal approach has substantially improved survival, its long-term toxicities can be particularly detrimental in the developing brain. Moreover, approximately 40% of patients ultimately experience disease recurrence, with particularly poor outcomes observed in subsets of Group 3 and Group 4 MB ^3^. Thus, there is a critical need for novel therapeutic strategies that improve tumor control while minimizing treatment-related toxicity in children with MB.

Protein phosphatase 2A (PP2A) is a major serine/threonine phosphatase that functions as a heterotrimeric complex composed of a catalytic C subunit, a scaffolding A subunit, and a diverse family of regulatory B subunits that determine substrate specificity ^4^. PP2A/B55 and PP2A/B56 holoenzymes act as tumor suppressors by regulating key oncogenic signaling pathways, including those driven by AKT and MYC ^5^. Moreover, recent studies revealed that PP2A is involved in energy metabolism, cell cycle, DNA replication, proliferation, apoptosis, and inflammatory responses ^6^. In MB, altered expression of PP2A regulatory subunits has been associated with specific molecular subgroups, especially increased expression of *PPP2R2C* (encoding B55γ) and *PPP2R2B* (encoding B55β) has been reported in SHH and Group 3 MB, respectively ^7^. These observations suggest that dysregulated PP2A signaling may contribute to the distinct biological properties of MB subgroups.

While infrequently mutated in human cancers, PP2A activity is tightly regulated by multiple endogenous PP2A inhibitor proteins (PIPs), such as protein phosphatase methylesterase 1 (PME1), cancerous inhibitor of PP2A (CIP2A), SET (also known as I2PP2A), and others ^8^. By inhibiting PP2A activity or altering its regulation and substrate specificity, PIPs can sustain oncogenic phosphorylation signaling and promote malignant phenotypes. Although the overexpression and oncogenic roles of PIPs have been extensively documented in adult cancers ^6,8–11^, their contribution to pediatric cancers in general, and to MB specifically, remains poorly understood. Whether PIPs represent functional drivers of MB progression, and whether their contributions differ across molecular subgroups, remains largely unexplored. This has recently become a very relevant question because CIP2A is amenable to targeting by small molecules. A recent study identified a druggable pocket in CIP2A ^12^, and ORIC Pharmaceuticals publicly announced the initiation of a clinical trial with a CIP2A mRNA inhibitor ^13^. Based on recent breakthrough studies, cancers with homologous recombination defects (HDR), such as BRCA mutations, would be obvious CIP2A-targeted therapy indications ^14–17^, but it is very important to understand what the therapeutic potential of CIP2A is in non-HDR cancers such as MB. Further, genetic inhibition of CIP2A does not influence mouse development or lifespan ^18^, indicating the CIP2A targeted therapies could be well tolerated.

To address the knowledge gap related to the functional role of endogenous PIPs in MB, we here combine database analyses, *in vitro* functional studies, mass spectrometry proteomics, and xenograft tumor models. Our results demonstrate that overexpression of each of the studied PIPs has a prognostic role in MB and identify both PME1 and CIP2A as drivers of MB *in vivo* tumorigenesis. Our unique functional data further demonstrate that conditional knockout of CIP2A from established MB tumors markedly reduced tumor progression and prolonged survival in both SHH and Group 3 *in vivo* models. Notably, CIP2A loss was also associated with increased inflammatory and immune-associated signaling and enhanced infiltration of macrophages, microglia, neutrophils, and natural killer (NK) cells. Together, our findings establish PIPs as important regulators of MB progression and identify CIP2A as a potentially therapeutically exploitable vulnerability in MB.

## Materials and Methods

### Cell culture

MB cell lines DAOY and D283-Med were obtained from ATCC (LGC Standards GmbH, Germany). Cells were maintained in Eagle’s minimum essential medium (MEM; Sigma-Aldrich) supplemented with 10% heat-inactivated fetal bovine serum (FBS; Bio-West), 2 mM L-glutamine, and 50 U/mL penicillin/streptomycin. HEK293FT cells were cultured in Dulbecco’s modified Eagle’s medium (DMEM; Sigma-Aldrich) supplemented with 10% FBS, 2 mM L-glutamine, 50 U/mL penicillin/streptomycin, and 500 µg/mL Geneticin (G418; Thermo Fisher Scientific). All cell lines were confirmed to be mycoplasma-negative by regular testing using the MycoAlert Mycoplasma Detection Kit (Lonza). MB cell lines were authenticated by short tandem repeat (STR) profiling (Eurofins Genomics, Germany). For experiments requiring CIP2A knockout, doxycycline (MedChemExpress) was added to the culture medium at a final concentration of 1 µg/mL.

### siRNA-based knockdown

DAOY cells (3 × 10^5^ cells per well) and D283 cells (8 × 10^5^ cells per well) were reverse-transfected in 6-well plates with siRNAs (Suppl. Table S1) using Lipofectamine RNAiMAX Reagent (Thermo Fisher Scientific) according to the manufacturer’s instructions. The following day, cells were counted and reseeded into 12-well plates for colony formation assays or 6-well plates for Western blot analysis.

### Colony formation assay

Colony formation assays were performed as described previously ^19^. For D283 assays requiring adherent growth, culture plates were coated with Matrigel (Corning) before cell seeding.

### Soft-agar assay

The soft-agar assay was performed as previously described ^20^ with some modifications. Briefly, DAOY cells (5000 cells per well) and D283 cells (2000 cells per well) were resuspended in growth medium containing 0.4% agarose (4% Agarose Gel; Thermo Fisher Scientific, Gibco) and seeded onto a bottom layer consisting of growth medium containing 1.2% agarose in 12-well plates. Cells were cultured for 21 days to allow colony formation. Subsequently, 100 µL of Nitro Blue Tetrazolium chloride (NBT; 1 mg/mL; Life Technologies) was added to each well overnight. Whole-well images were acquired using a Zeiss Axio Zoom.V16 stereomicroscope. Colonies were quantified using Fiji software, and colonies ≥50 µm in diameter were counted. The same imaging and analysis settings were applied across all experimental conditions.

### siRNAs and DNA constructs

Custom DNA oligonucleotides (Suppl. Table S1) were obtained from Integrated DNA Technologies (IDT, Belgium). For generation of the doxycycline-inducible sgRNA constructs, individual oligonucleotide pairs were annealed and cloned into the FgH1tUTG plasmid (Addgene plasmid #70183) digested with BsmBI (Fermentas), following the ZhangLab’s Target Sequence Cloning Protocol. Competent *E. coli* Stbl3 cells (Invitrogen) were transformed with the constructs according to the manufacturer’s instructions. Plasmids were purified, and the integrity of the cloned sequences was verified by Sanger sequencing at FIMM Genomics iLab (University of Helsinki, Finland).

### Lentivirus production and generation of doxycycline-inducible isgCIP2A DAOY and D283 cell lines

HEK293T packaging cells were co-transfected with pMDLg/pRRE (Plasmid #12251, Addgene), pRSV-Rev (Plasmid #12253, Addgene), pMD2.G (Plasmid #12259, Addgene), and corresponding pFgH1tUTG-isgCIP2A (Suppl. Table S1) using Lipofectamine 2000 (Life Technologies), according to the manufacturer’s instructions. After 48 hours, the culture supernatants containing lentiviral particles were collected, filtered through a 0.45-µm syringe filter, and stored at −80°C. DAOY-Cas9 and D283-FuCas9 cells were transduced with corresponding lenti-isgCIP2A preparations in the presence of polybrene (8 µg/mL; Sigma-Aldrich) and incubated overnight. Two weeks later, transduced cells were enriched by fluorescence-activated cell sorting (FACS) using a Sony SH800 Cell Sorter. DAOY cells were sorted based on GFP expression, whereas D283 cells were sorted based on double-positive mCherry/GFP expression. For DAOY cells, single-cell-derived clones were subsequently generated, and CRISPR/Cas9-mediated editing was confirmed by deep sequencing of PCR amplicons performed at CCIB DNA Core (Massachusetts General Hospital, Boston, US).

### Generation of PME1 knockout cell lines

PME1 knockout DAOY and D283 cell lines were generated using a CRISPR/Cas9-based approach as previously described ^21^.

### Histology

The tissue microarray containing samples from the Finnish medulloblastoma cohort ^22^ was kindly provided by Docent Olli Tynninen (Helsinki University Hospital, Finland) and reused in the present study. All histological staining was performed at the Histology Core Facility, Institute of Biomedicine, University of Turku, Finland. Primary antibodies and concentrations are listed in Supplementary Table S1. Slides were scanned using a Pannoramic 250 Flash scanner (3DHISTECH), and images were processed using SlideViewer (Version 2.6), then arranged in CorelDRAW (Version 21.2.0.706). The percentage of IHC-positive cells at tumor edges was quantified using QuPath (v0.7.0), analyzing at least five representative areas per tumor at 20X magnification.

### Mouse experiment

All animal experiments were approved by the National Animal Experiment Board of Finland (ESAVI/11684/2021 and ESAVI/27722/2024 licenses) and performed in accordance with the guidelines of the Institutional Animal Care and Use Committees of the University of Turku, Finland.

Female athymic nude mice (Crl:NU(Ncr)-Foxn1nu; Charles River Laboratories, Sulzfeld, Germany), 4–6 weeks of age, were used in all experiments. Mice were housed under pathogen-free conditions in individually ventilated cages (IVCs; Tecniplast), with up to five mice per cage, at the Central Animal Laboratory, University of Turku, Finland. Environmental conditions were maintained at a 12h:12h light-dark cycle, a temperature of 21±3°C, and relative humidity of 55±15%. Mice were provided with an irradiated soy protein-free diet (2920X; Envigo-Teklad Diets) and autoclaved tap water *ad libitum*. For conditional doxycycline-induced gene deletion, doxycycline was administered in the drinking water at 2 mg/mL supplemented with 5% sucrose (Sigma-Aldrich). Vehicle and doxycycline solutions were prepared weekly.

For subcutaneous (s.c.) xenografts, DAOY cells (2 x 10^6^) suspended in 150 µL PBS and 150 µL Matrigel (Corning) were inoculated subcutaneously under isoflurane anesthesia. Mice were weighed weekly, and tumor dimensions were measured twice weekly using a digital caliper. Tumor volume was calculated as V = W2 x L/2 (W—shorter diameter, L—longer diameter of the tumor). At an average tumor volume of 125 mm³, mice were randomized into two treatment groups using the web-based MANILA tool ^23^. GFP fluorescence was monitored using a Xenogen IVIS Spectrum system (Caliper Life Sciences) and quantified with Living Image software. At study termination, tumors were excised, weighed, and divided. One portion was snap-frozen in liquid nitrogen, while the other was fixed in 10% formalin for 48 hours and stored in 70% ethanol for further processing.

For intracranial (i.c.) xenograft experiments, D283 cells (1 x 10^5^) suspended in 5 µL of PBS were injected into the brain as previously described ^24^. Injection coordinates relative to bregma were 1 mm posterior, 2 mm right, and 3 mm deep. Mice were weighed at least twice weekly and euthanized upon signs of terminal tumor burden, including >15% weight loss, hunched posture, cranial protrusion, or severe neurological symptoms. Brains were dissected and fixed in 10% formalin.

### Zebrafish experiments

Tg(mpeg1.1:Lifeact-mRuby) zebrafish line was generated into the AB-strain genetic background through Tol2-mediated transgenesis of the mpeg1:LifeAct-mRuby plasmid, a gift from Anna Huttenlocher (Addgene plasmid # 166977), grown to adulthood, outcrossed with the wild-type AB strain, and screened for mRuby-positive offspring (F1 generation). F1-F2 generation adults were housed in an Aqua-Schwarz PP-module stand-alone system under license MMM/465/712-93 (Ministry of Agriculture and Forestry of Finland) at a 12h:12h light-dark cycle. Embryos were bred at 28°C and grown in E3 medium, subjected to 0.2 mM 1-phenyl-2-thiourea (PTU; Thermo Fisher) to prevent pigmentation. Staging of larvae at 48 hours post-fertilization (hpf) was performed as in ^25^. Imaging was performed with a Ti2-E Crest V3 (Nikon) using a CFI Apochromat LWD Lambda S 40XC WI DIC N2 objective (Nikon) and a Kinetix sCMOS (3200 x 3200) detector (Teledyne), operated through NIS-Elements AR (Nikon), acquiring Z-stacks at 80 μm with a 1 μm step size. For microglial and tumor segmentation, and to analyze microglial distribution within the tumor perimeter, we built a Fiji (1.54p) macro to threshold maximum-intensity projections from separate channels, detect particles, and save them as individual ROIs. The plot generation was done using the SuperPlotsOfData web app ^26^. For MB xenografts, 48hpf Tg(mpeg1.1:Lifeact-mRuby) larvae were dechorionated, anesthetized with 0.04% tricaine methane sulfonate (MS-222, E10521, Sigma-Aldrich) in E3, and screened for transgene positivity. Larvae were embedded in 1% low-melting agarose (A9414, Sigma-Aldrich) in E3 with 0.04% MS-222, and 2 nL of 5 x 10^6^ cells /mL, freshly suspended in PBS, was injected into the rhombencephalic ventricle. Pre-warmed 34°C E3 was added on top of the larvae, and they were allowed to recover for 1 hour at 34°C. This was followed by quick screening of GFP-positive cancer cells in each injected larvae, after which they were unmounted, returned to 34°C with E3 + 0.2 mM PTU, and kept there until fixation at indicated time points (24-, 48-, and 72 hours post-injection), using 4% PFA overnight, at +4°C. Based on EU Directive 2010/63/EU, the experiments, as conducted here, with fish embryos of the age up to 5 days post-fertilization, are exempt from requiring a project license.

For whole-mount immunostaining, larvae washed with PBS containing 0.5% Triton-X (PBS-T; Thermo Fisher) were permeabilized with acetone for 20 min at −20°C, briefly washed, blocked overnight with 10% goat serum in PBS-T, and stained with 1:200 dilution of anti-RFP (Rockland) in 1% goat serum in PBS-T for 48 hours at +4°C. Following 3 x 20 min washes with PBS-T, 1:500 Alexa Fluor 568 (Thermo Fisher) secondary antibody and 2 μg/mL DAPI were added in 1% goat serum in PBS-T for another 48 hours at +4°C. For imaging, larvae were washed 4 x 15 min with PBS-T, 2x with PBS, and then mounted dorsoventrally in custom molds made of 1.5% agarose in PBS ^27^.

### LC-MS/MS analysis

Snap-frozen xenograft tumor samples were powdered as previously described ^28^. LC-ESI-MS/MS analyses were performed on a Bruker timTOF Flex mass spectrometer (Bruker Daltonik GmbH) at the Turku Proteomics Core facility.

### Statistical analyses

The statistical analyses were done using GraphPad Prism (Version 11.1.0). Results in this study are presented as mean ± SD from at least three independent experiments unless otherwise stated. The sample size of each experiment is indicated in the figure legends. Parametric statistical tests (Unpaired t-test, ANOVA) were used for data passing a normal distribution (Shapiro-Wilk’s, Kolmogorov-Smirnov’s), or appropriate non-parametric statistical tests (Mann-WhitneyU, Kruskal-Wallis, Mantel-Cox). The log-rank test was used to compare survival curves. P values less than 0.05 were considered statistically significant.

### Data availability

All data supporting the findings of this study are available from the corresponding author upon request.

## Results

### PP2A inhibitor proteins are associated with the worst prognosis in medulloblastoma patients

One of the open scientific questions is how redundant functions and expression profiles of different PIPs are in cancer. Addressing this in relation to MB, analysis of publicly available transcriptome data from 763 primary MB tumors ^2^ revealed differential expression of the following PIPs: CIP2A, PME1, SET, ARPP19, ANP32A, TIPRL, and ENSA (Fig. 1A, Suppl. Fig. S1A) across the four molecular subgroups of MB: WNT, SHH, Group 3, and Group 4. CIP2A and SET were most highly expressed in the WNT subgroup, whereas PME1 and TIPRL were most highly expressed in Group 4, and ARPP19, ANP32A, and ENSA were most highly expressed in the SHH subgroup, respectively (Fig. 1A and Suppl. Fig. S1A). We next analyzed an independent dataset comprising 45 primary MB tumors (Archer et al., 2018) to assess protein expression levels of the selected PIPs. Protein expression of PME1 was significantly increased in Group 4, whereas SET protein expression was elevated in WNT and Group 3 tumors. Although the protein data were indicative of overexpression of CIP2A in WNT subgroup, these results did not reach statistical significance due to the low number of WNT subgroup samples (Fig. 1B).

**Figure 1.**
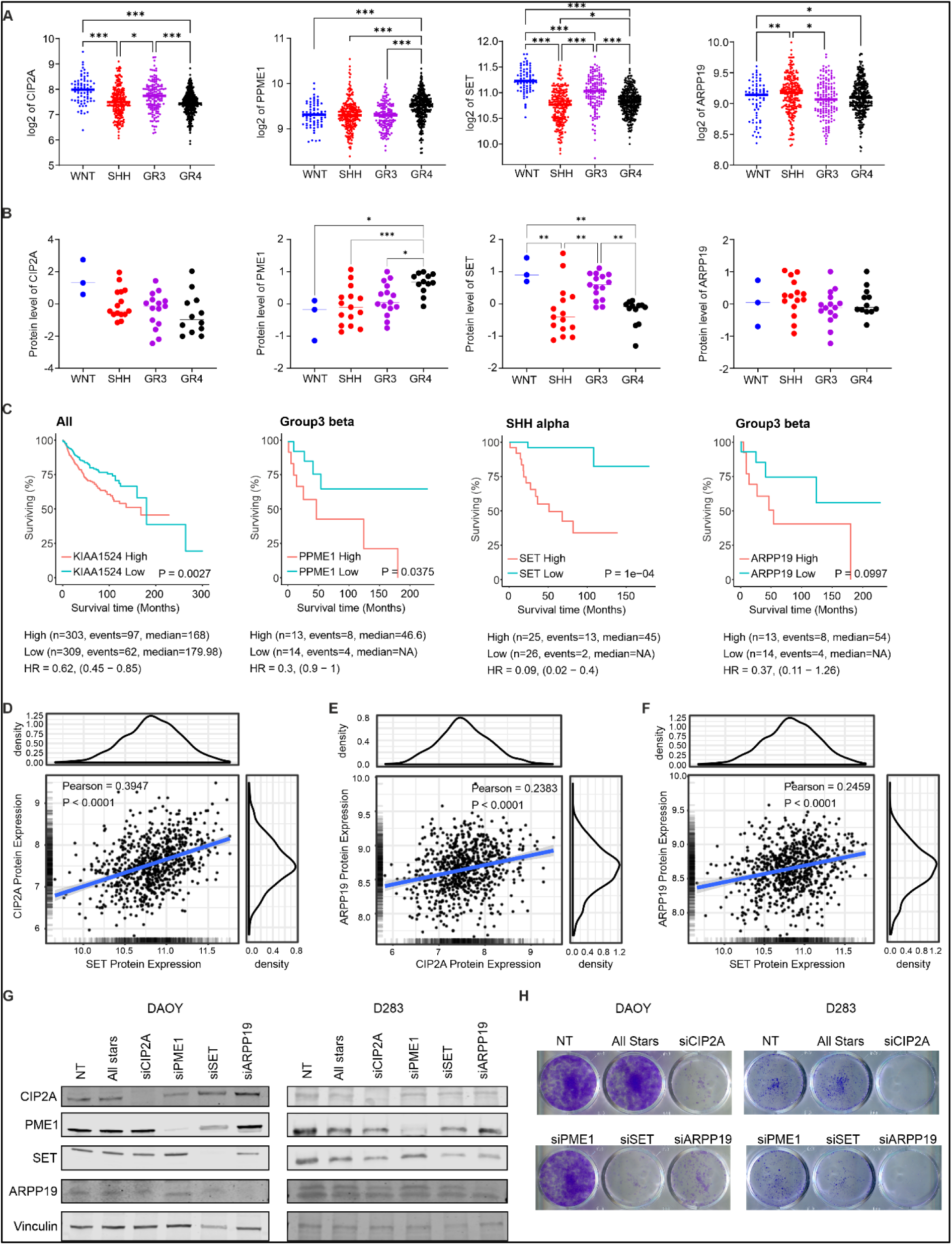
Expression of PP2A inhibitor proteins is associated with poor prognosis in MB. **(A)** mRNA expression levels of the PP2A inhibitor proteins (PIPs) CIP2A, PME1, SET, and ARPP19 across the four molecular subgroups of MB in the Cavalli dataset. Two-way ANOVA, P < 0.05 (*), P < 0.01 (**), P < 0.001 (***). **(B)** Protein expression levels of CIP2A, PME1, SET, and ARPP19 across MB subgroups, based on data reported by Archer et al. (2018). Two-way ANOVA, P < 0.05 (*), P < 0.01 (**), P < 0.001 (***). **(C)** Kaplan–Meier survival curves of MB patients stratified according to high or low expression of *CIP2A (KIAA1524)*, *PPME1*, *SET*, and *ARPP19*, based on the Cavalli dataset. Statistical significance was assessed using the log-rank test. **(D-F)** Pearson correlation analysis of CIP2A, SET, and ARPP19 expression across MB samples in the Cavalli dataset. Correlations between CIP2A and SET (D), ARPP19 and CIP2A (E), and ARPP19 and SET (F) are shown. **(G)** Immunoblot analysis of CIP2A, PME1, SET, and ARPP19 protein levels in DAOY and D283 MB cells 96 h after siRNA transfection. Vinculin was used as a loading control. **(H)** Representative images of colony formation assays in DAOY and D283 cells following siRNA-mediated depletion of CIP2A, PME1, SET, or ARPP19. Experiments were performed twice in duplicate.

We then investigated whether expression of these PIPs was associated with patient outcome. Analysis of the Cavalli dataset ^2^ showed that high expressions of CIP2A, PME1, SET, and ARPP19 were associated with poor prognosis (Fig. 1C). Notably, high CIP2A expression was consistently associated with poor outcome across the entire cohort, whereas the prognostic associations of PME1, SET, and ARPP19 were more subgroup-dependent (Fig. 1C). Importantly, further analysis of the Cavalli dataset revealed moderate positive correlations between CIP2A, SET, and ARPP19 expression (Fig. 1D-F), suggesting that these endogenous PIPs may co-operatively promote MB progression.

To investigate the functional role of PIPs with clinical relevance (Fig. 1C) in MB cell growth, we depleted CIP2A, PME1, SET, and ARPP19 using siRNAs in two MB cell lines, DAOY (SHH group) and D283 (Group 3) (Fig. 1G), and assessed clonogenic growth using a colony formation assay (Fig. 1H). Knockdown of CIP2A, SET, and ARPP19 markedly impaired colony growth in both cell lines, indicating that these PIPs contribute to MB cell proliferation or survival. Surprisingly, PME1 depletion had only a modest effect on colony growth of these MB cells, suggesting that this assay might not be able to capture its potential oncogenic role indicated by the overexpression and prognostic data (Fig. 1A-C).

### PME1 promotes Group 3 MB progression in vivo

The lack of impact of PME1 depletion on MB cell colony growth in plastic is consistent with recent results from prostate cancer cells in which PME1 was dispensable for growth in plastic, but supported both anchorage-independent and tumor growth, and had a strong prognostic role ^29^. Therefore, to further study the potential impact of PME1 loss on MB anchorage-independent growth, we generated PME1 knockout in DAOY and D283 cell lines. We used previously validated lentiviral constructs expressing either a non-targeting gRNA (gNTC) or a gRNA targeting *PPME1* (gPME1) ^24^. In contrast to the high knockout efficiency previously reported in glioblastoma cells ^24^, PME1 knockout efficiency in the MB cell lines was approximately 50%, as confirmed by immunoblotting and qRT-PCR analysis (Fig. 2A-B). We further generated single-cell-derived clones from the DAOY gPME1 population. However, despite screening multiple clones, we were unable to identify clones with higher PME1 knockout efficiency than that observed in the bulk population (data not shown). The inability to obtain a complete knockout of PME1 indicates that although MB cells can tolerate transient PME1 suppression by siRNA, complete loss of this gene is not tolerated in MB cells. Consistent with this observation, CRISPR/Cas9 loss-of-function data from the DepMap portal identified *PPME1* gene among the top 10 preferentially essential genes in DAOY cells (Suppl. Fig. S1C).

**Figure 2.**
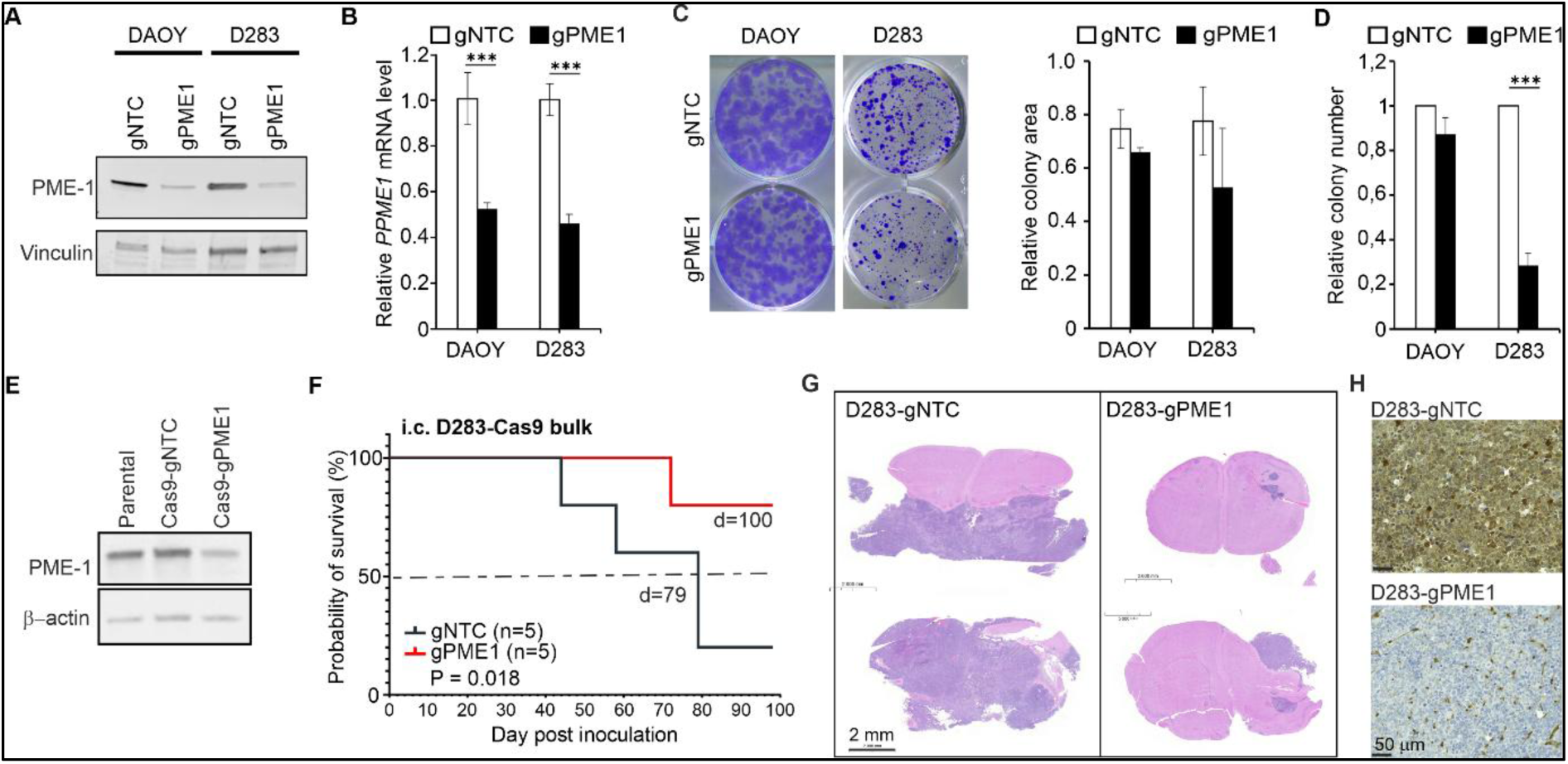
PME1 promotes Group 3 MB progression in vivo.(A) Immunoblot analysis of PME1 protein levels in DAOY and D283 cells edited with a non-targeting gRNA (gNTC) or a gRNA targeting *PPME1* gene (gPME1). **(B)** qRT-PCR analysis of PME1 mRNA expression in DAOY and D283 gNTC and gPME1 cells. Relative mRNA expression was normalized to ribosomal protein L39 (RPL39), used as the housekeeping gene. *n* = 3; data are presented as mean ± s.d.; unpaired *t*-test. **(C)** Representative images (left) and quantification (right) of colony formation assays in DAOY and D283 gNTC and gPME1 cells. Experiments were performed twice, with each experiment conducted in triplicate; t-test. **(D)** Quantification of soft-agar colony formation in DAOY and D283 gNTC and gPME1 cells. Colonies ≥50 µm in diameter were counted. Data represent *n* = 3 independent experiments; *t*-test. **(E)** Immunoblot validation of PME1 knockout in D283 cells before intracranial (i.c.) implantation. **(F)** Kaplan–Meier survival analysis of mice in an intracranial xenograft model following implantation of D283 gNTC or gPME1 cells. The total number of mice (n) and median survival for each group are indicated; log-rank (Mantel-Cox) test. **(G)** Representative brain sections stained with H&E from mice in (F). Scale bar, 2 mm. **(H)** Representative images of PME1 immunohistochemical (IHC) staining in brain tumors from (F). Scale bar, 50 µm. B, C, D t-test, P < 0.001 (***).

We first examined the effect of genetic PME1 loss on anchorage-dependent cell growth using a colony formation assay. In both cell lines, PME1 knockout resulted in a small reduction in colony formation without reaching statistical significance (Fig. 2C). However, consistent with the prognostic role of PME1 in Group3 MB, PME1 knockout significantly impaired the growth of D283 cells under anchorage-independent conditions as assessed by a soft agar assay (Fig. 2D). Based on both the clinical role of PME1 in Group3 MB (Fig. 1C) and the pronounced soft-agar phenotype observed in D283 cells, we selected this cell model for following *in vivo* studies.

gPME1 D283 cells with approximately 50% reduced PME1 protein expression and their non-targeting control (gNTC) cells were orthotopically implanted into the brains of nude mice (Fig. 2E). PME1 knockout significantly prolonged median survival compared with control cells with only one mouse with PME1 targeted tumors had to be sacrificed over 100-day observation period (Fig. 2F). In addition, tumors derived from gPME1 cells were smaller than those formed by control cells, as demonstrated by histological examination (Fig. 2G, H). These findings demonstrate that PME1 contributes to the growth and progression of Group 3 MB *in vivo*.

We next evaluated PME1 protein expression in a Finnish tissue microarray cohort comprising 33 MB samples ^22^. Molecular subgroup information was not available for this cohort; therefore, PME1 expression could not be assessed in relation to specific MB molecular subgroups. In the entire cohort, PME1 immunoreactivity was low in 2 samples (6%), moderate in 10 samples (30%), and high in 21 samples (64%) (Table 1, Suppl. Fig. S2).

**Table 1.** PME1 immunohistochemical staining intensity in the Finnish MB tissue microarray cohort (n = 33).

| **PME1 staining intensity** | **No. of samples** | **Percentage (%)** |
|---|---|---|
| Low | 2/33 | 6% |
| Moderate | 10/33 | 30% |
| High | 21/33 | 64% |
| **TOTAL** | **33/33** | **100** |

Together, these findings demonstrate that PME1 loss impairs anchorage-independent growth and suppresses tumor progression *in vivo*, supporting a role for PME1 as a novel Group 3 MB oncoprotein.

### Conditional CIP2A depletion has preclinical therapeutic impact in MB

CIP2A has been shown to promote xenograft growth of various cancer types ^6,11,30^, but its role as a potential therapy target protein by inhibiting its expression in established tumors has, to our knowledge, not been demonstrated so far. To investigate the role of CIP2A as a potential MB therapy target, we used a doxycycline-inducible small guide RNA (isgRNA) system ^31^ to conditionally disrupt CIP2A expression. Two independent sgRNAs targeting distinct exons (Suppl. Table S1) were used to achieve reliable CIP2A knockout following 72 hours of doxycycline treatment in DAOY and D283 MB cell lines. For the construct targeting Exon 1 in DAOY cells, we additionally generated a single-cell clone. Knockout efficiency was confirmed by Western blotting (Fig. 3A), and CRISPR/Cas9-induced mutations were validated by deep sequencing of PCR amplicons (Suppl. Fig. S3).

**Figure 3.**
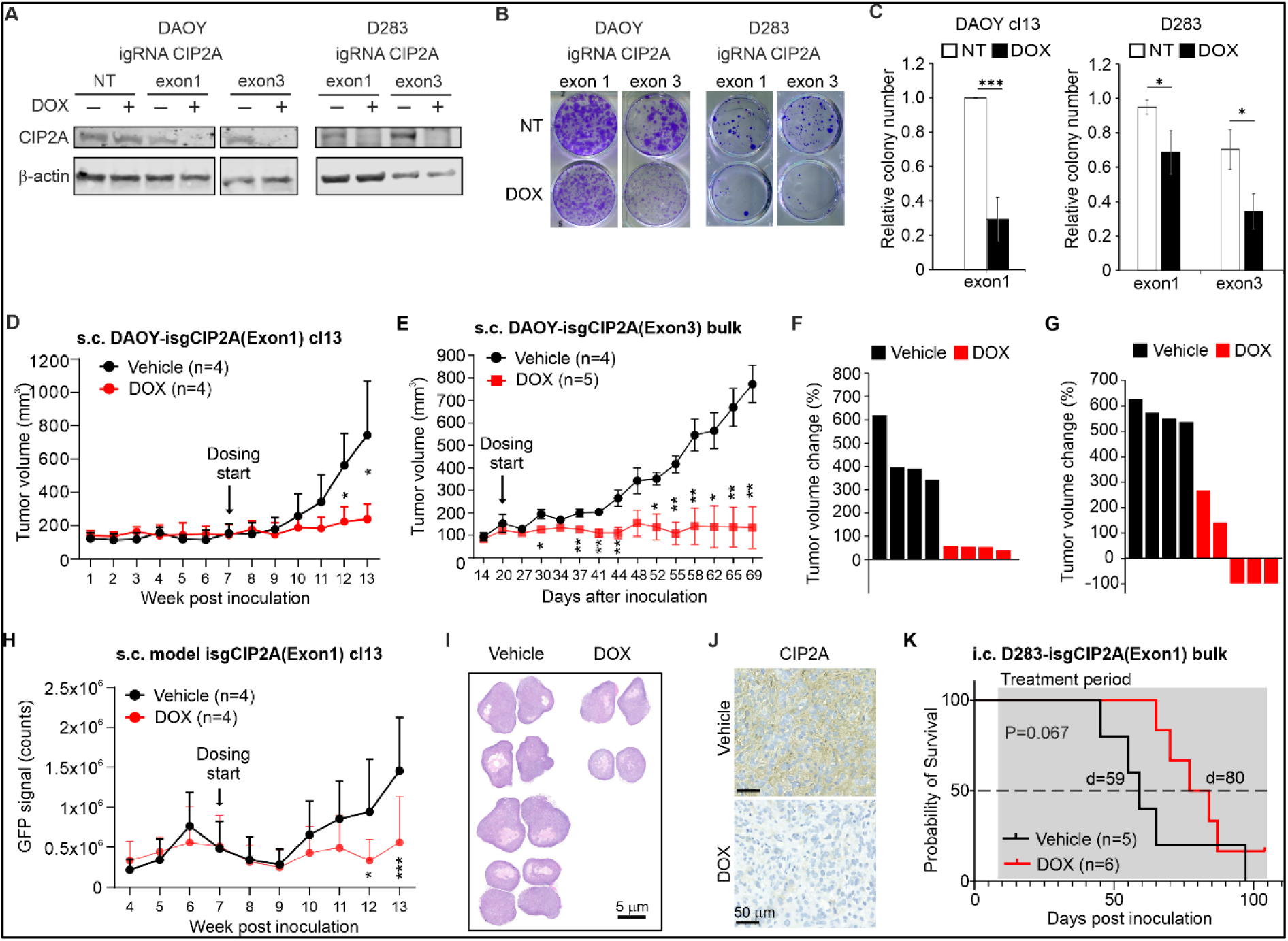
Preclinical therapeutic activity of CIP2A targeting in established MB tumors. **(A)** Immunoblot analysis of CIP2A protein levels in DAOY and D283 cells containing a doxycycline-inducible sgRNA cassette targeting CIP2A. CIP2A knockout was induced by treating cells with doxycycline (1 µg/mL) for 72 hours. **(B)** Representative images of colony formation assays in DAOY and D283 cells containing a doxycycline-inducible sgRNA cassette targeting CIP2A. **(C)** Quantification of soft-agar colony formation assays in DAOY and D283 cells containing a doxycycline-inducible sgRNA cassette targeting CIP2A. Colonies ≥50 µm in diameter were counted. Data are presented as mean ± SD from three independent experiments performed in triplicate; t-test, P < 0.05 (*), P < 0.001 (***). **(D, E)** Quantification of tumor volumes in DAOY subcutaneous xenografts following conditional CRISPR/Cas9-mediated disruption of CIP2A in vivo. Two independent sgRNAs targeting CIP2A Exon 1 (single-cell-derived clone 13, D) or Exon 3 (bulk population, E) were used. When tumors reached approximately 125 mm³, doxycycline (DOX; 2 mg/mL) was provided in the drinking water to induce expression of CIP2A-specific sgRNAs. **(F, G)** Waterfall plots showing individual tumor responses corresponding to the experiments shown in (D) and (E), respectively. A value of 0 represents no change from baseline in 125 mm³. Negative values indicate tumor shrinkage, whereas positive values indicate tumor growth. **(H)** Quantification of GFP fluorescence signal from tumors in the experiment shown in (D). **(I)** H&E staining of tumor sections from the experiment shown in (E). Scale bar, 5 µm. **(J)** Representative images of CIP2A IHC staining in tumors from the experiment shown in (E). Scale bar, 50 µm. **(K)** Kaplan–Meier survival analysis of the orthotopic xenograft model generated using D283-isgCIP2A cells targeting Exon 1. On day 7 after tumor cell implantation, mice were randomized into two groups, and doxycycline (DOX; 2 mg/mL) was provided in the drinking water. The total number of mice (n) and median survival for each group are indicated; log-rank (Mantel-Cox) test. D, E, H t-test P < 0.05 (*), P < 0.01 (**), P < 0.001 (***).

We first examined the effects of CIP2A loss on both anchorage-dependent and anchorage-independent cell growth. Conditional CIP2A knockout resulted in a significant reduction in colony formation on plastic (Fig. 3B) and in soft agar (Fig. 3C) in both cell lines, indicating that CIP2A is required to sustain the proliferative and tumorigenic properties of MB cells *in vitro*.

To assess the impact of CIP2A on MB growth *in vivo*, we first employed a subcutaneous xenograft model, which allowed for straightforward monitoring of tumor growth. We used DAOY-isgCIP2A cells as both a single-cell clone and a bulk population. Once tumors reached approximately 125 mm³, animals were randomized and administered either vehicle or doxycycline in the drinking water. In both models, the tumors stopped growing upon doxycycline administration (Fig. 3D, E, Suppl. Fig. S5) and at the endpoint, tumors in the doxycycline-treated groups were significantly smaller than those in the vehicle-treated control groups (Fig. 3F, G). The reduction in GFP signal observed in doxycycline-treated animals was consistent with tumor volumes measured by caliper (Fig. 3H). Notably, in the DAOY-isgCIP2A Exon 3 bulk population, 3 of 5 xenografted animals had no detectable tumors remaining at the end of the experiment (Fig. 3I). Further histological analysis confirmed loss of CIP2A expression in doxycycline-treated tumors (Fig. 3J). The specificity of the CIP2A antibody was confirmed by IHC staining of a cell microarray (CMA) of depleted cells embedded in paraffin ^32^ (Suppl. Fig. S4). These findings demonstrate that conditional disruption of CIP2A strongly suppresses MB growth *in vivo* and, in some cases, results in complete tumor regression. To further determine whether CIP2A contributes to tumor progression in an orthotopic model, we used D283-isgCIP2A cells in an intracranial xenograft model. Conditional disruption of CIP2A prolonged the survival of tumor-bearing mice (Fig. 3K, Suppl. Fig. S5), further supporting a critical role for CIP2A in MB progression *in vivo*.

Together, these findings establish CIP2A as a potential novel MB therapy. The results were consistent across *in vitro* and *in vivo* models, and the observed effects were reproduced using independent gRNAs.

### CIP2A knockout in MB cells remodels the tumor microenvironment

To investigate the mechanisms associated with tumor regression by CIP2A loss *in vivo*, we performed phosphoproteomic analysis of subcutaneous DAOY-isgCIP2A (Exon 1) clone 13 endpoint tumors (Suppl. Table S2). CIP2A-deficient tumors displayed significant dephosphorylation of 67 proteins, whereas 48 proteins displayed increased phosphorylation (Fig. 4A and Suppl. Table S3). Since subcutaneous xenografts contain both human tumor cells and mouse-derived stromal and immune cells, we next separated the peptides according to their species of origin and performed Gene Set Enrichment Analysis (GSEA) independently using the corresponding human and mouse Hallmark gene sets (Suppl. Table S4). The human proteome revealed enrichment of pathways associated with tumor-cell stress, metabolic adaptation, and reduced cell survival, including apoptosis, hypoxia, and glycolysis, which is consistent with the impaired tumor growth observed following CIP2A loss (Fig. 4B). The enrichment of epithelial–mesenchymal transition was associated with changes in the phosphorylation of cytoskeletal and intermediate-filament proteins like lamin A/C, vimentin, nestin, and others (Fig. 4A and Suppl. Table S3). Interestingly, both human and mouse proteomes showed enrichment of inflammatory and immune-associated pathways, including IL2–STAT5 signaling, inflammatory response, and complement (Fig. 4C). The mouse proteome showed enrichment of interferon-α and interferon-γ responses and allograft rejection. The enrichment of these mouse-derived immune signatures suggests increased representation and/or activation of host immune cells in CIP2A-deficient tumors. To further characterize the stromal and immune response, we focused on mouse proteins exclusively detected in CIP2A knockout tumors but not in control tumors. Ten proteins were identified (Fig. 4D), and most of them were associated with myeloid-cell function and immune regulation, including LYZ2, ACOD1, MFGE8, and GAS6, while GZMC and IRF4 are associated with activated NK cells. Together, these findings provided evidence for increased representation of immune and stromal components in CIP2A loss tumors.

**Figure 4.**
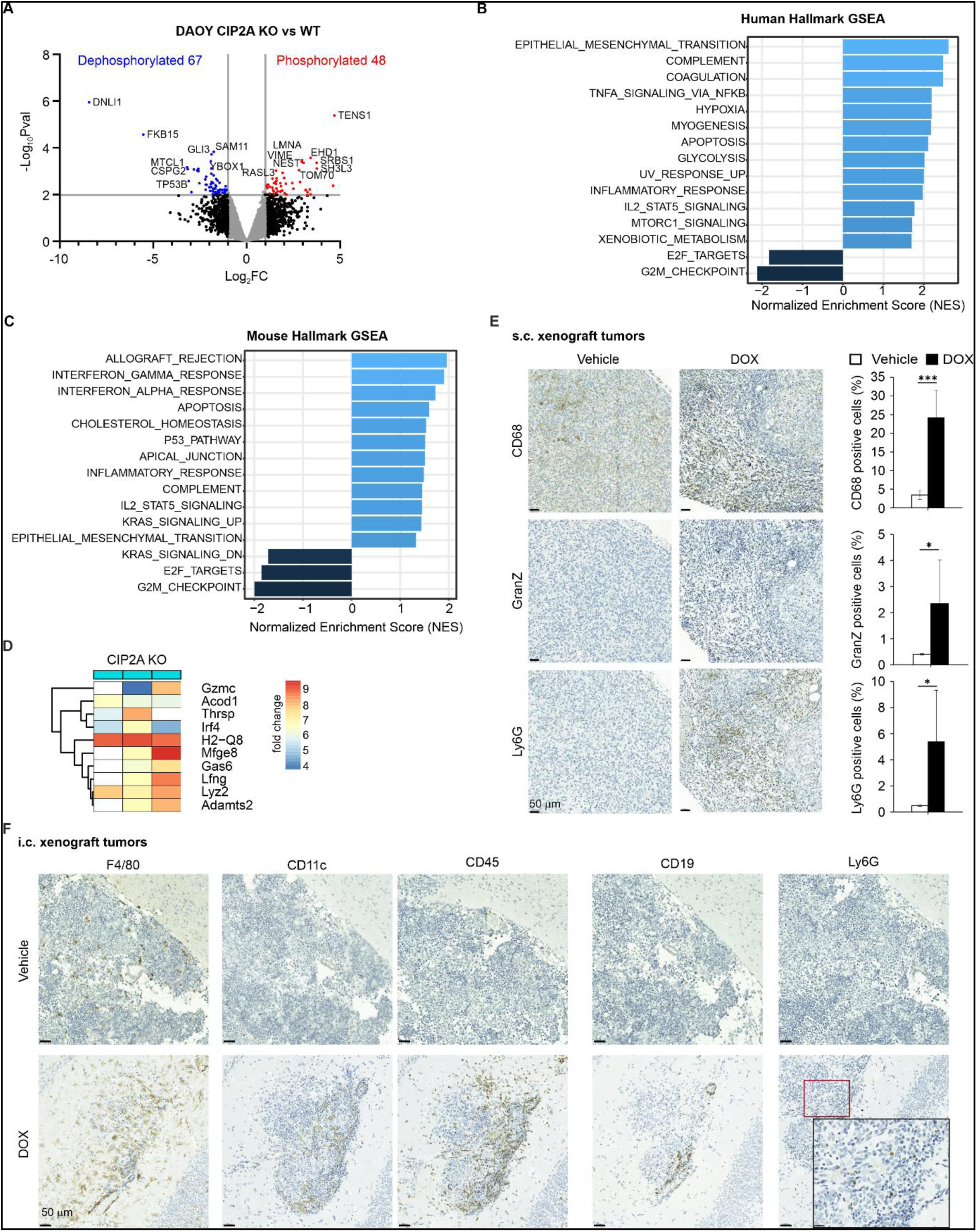
Loss of CIP2A in MB cells reshapes the tumor microenvironment and enhances immune cell recruitment. **(A)** Volcano plot showing differentially regulated phosphorylation sites in s.c. DAOY tumors following CIP2A knockout compared with CIP2A WT tumors. Significantly hyperphosphorylated proteins are shown in red and hypophosphorylated proteins in blue (log₂FC > 1 or < −1; *p* < 0.01). **(B-C)** Gene Set Enrichment Analysis (GSEA) of human (B) and mouse (C) Hallmark gene sets in s.c. DAOY CIP2A knockout tumors compared with CIP2A WT tumors**. (D)** Heatmap showing mouse-derived proteins detected in CIP2A knockout tumors but absent from CIP2A WT tumors. **(E)** Representative images of CD68, Granzyme B, and Ly6G IHC staining (left) and corresponding quantification (right) in s.c. DAOY-isgCIP2A (Exon1) cl13 tumors. Scale bar, 50 µm. Data are presented as mean ± SD; t-test P < 0.05 (*), P < 0.01 (**), P < 0.001 (***). **(F)** Representative images of F4/80, CD11c, CD45, CD19, and Ly6G IHC staining in i.c. D283-isgCIP2A (Exon1) bulk tumors. Scale bar, 50 µm (main images) and 20 µm (magnified inserts).

We next validated proteomic findings by immunohistochemistry using lineage-associated immune markers in two independent xenograft models. In the DAOY subcutaneous model, CIP2A knockout tumors showed increased staining for CD68, Granzyme B, and Ly6G, which is consistent with increased macrophages, activated NK cells, and neutrophils, respectively (Fig. 4E). In the D283 intracranial model, CIP2A knockout tumors showed increased staining for macrophages and other myeloid cells by F4/80 and CD11c, white blood cells by CD45 and B lymphocytes by CD19 (Fig. 4F). The robust increase in F4/80 staining in CIP2A-deficient intracranial tumors was consistent with the myeloid signature observed in the proteomic analysis. F4/80 also labels microglia, the resident macrophage population of the brain. Notably, abundant microglia were observed in the brain parenchyma surrounding CIP2A-deficient tumors, suggesting that CIP2A loss promotes recruitment and/or activation of microglia within the orthotopic tumor microenvironment. This feature was specific to the intracranial model and could not be assessed in the subcutaneous xenografts. Ly6G staining indicated limited neutrophil accumulation in the D283 intracranial model. Nevertheless, neutrophil recruitment was observed in both *in vivo* models, suggesting that this feature was conserved across the two models.

Finally, to demonstrate that CIP2A depletion has direct effects on myeloid-cell recruitment, we used a zebrafish xenograft model ^33^ (Fig. 5A). CIP2A-deficient DAOY and D283 cells showed increased accumulation of microglia/macrophages within and surrounding tumor areas compared with control cells at 48 and 72 hours after tumor-cell injection as compared to their control cells (Fig. 5B-E).

**Figure 5.**
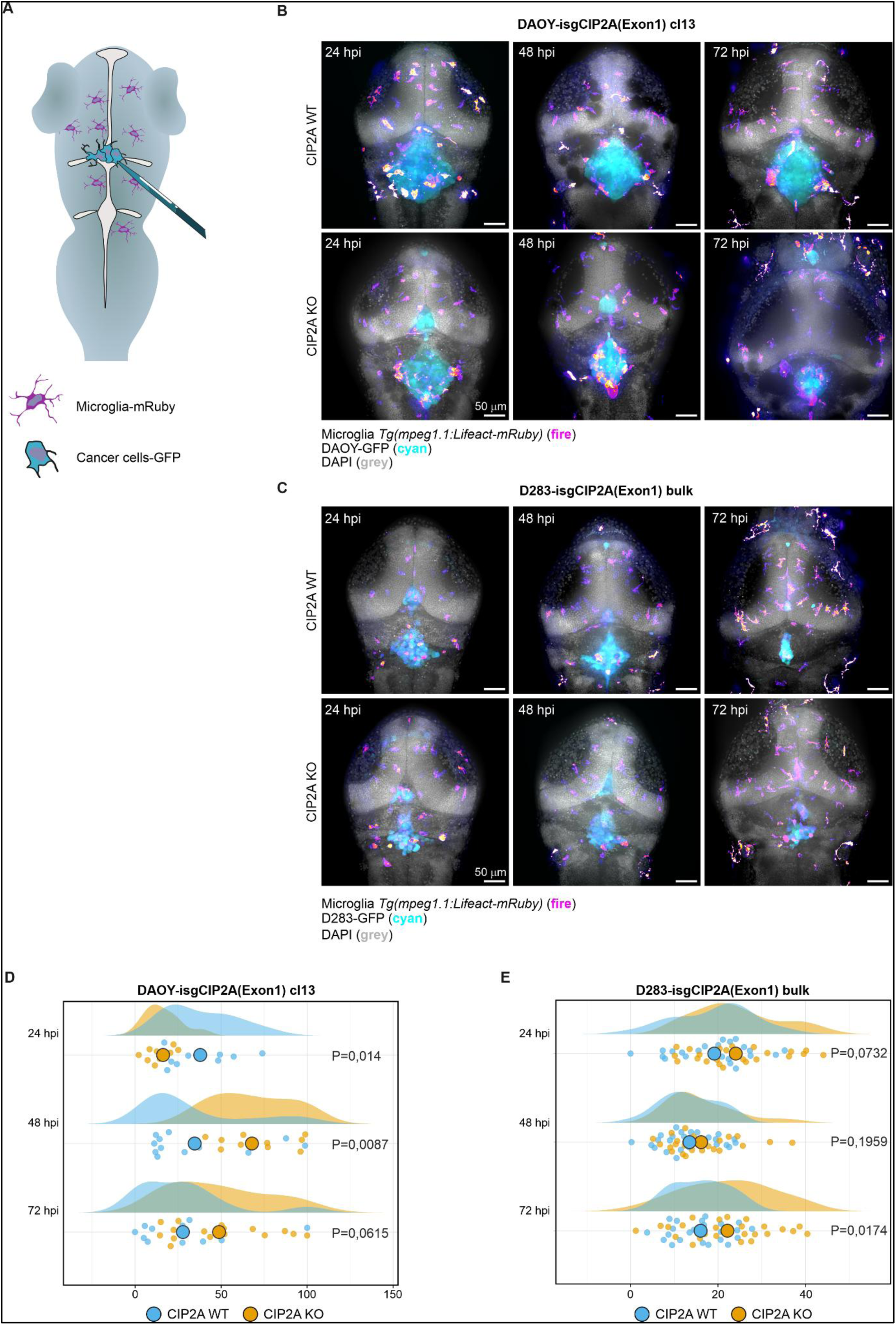
CIP2A loss induces macrophage tumor infiltration in a zebrafish xenograft model. **(A)** Schematic representation of the zebrafish model used to assess mRuby-positive microglial motility following injection of GFP-positive cancer cells (DAOY or D283) into the rhombencephalic ventricle. **(B-C)** Representative images showing microglia/macrophages (fire) within and surrounding MB cancer cells (cyan) in DAOY (B) and D283 (C) tumors at 24, 48, and 72 hours post-injection (hpi). Nuclei were stained with DAPI (grey). CIP2A loss was induced by doxycycline treatment for 72 hours before cell injection. Scale bar, 50 µm. **(D-E)** Quantification of the segmented microglial area within DAOY (D) and D283 (E) tumors as raincloud plots with data distribution at 24, 48, and 72 hpi, displaying increased microglial infiltration in KO tumors over the parental ones. Individual dots are separate xenografts; large circles indicate the mean, t-test.

Together, the integrated proteomic, histological, and zebrafish data show that CIP2A loss in MB cells drives remodelling of the tumor microenvironment by increased macrophage/microglia infiltration.

## Discussion

New therapies for MB are needed, and PIPs have emerged recently as a novel class of oncoproteins in different cancer types. However, their role in MB is largely unknown. In this study, we investigated the contribution of PIPs to MB progression and identified CIP2A and PME1 as both drivers of MB tumorigenicity and potential therapeutic vulnerabilities. By analysing public transcriptomic data of primary MB samples ^2^, we demonstrated a strong association between high CIP2A expression and poor patient outcome across MB samples, whereas other PIPs displayed more pronounced molecular subgroup-specific expression patterns. Importantly, conditional CIP2A knockout markedly suppressed progression of established MB tumors *in vivo* and prolonged survival in both SHH and Group 3 MB models. PME1 also contributed to MB growth, with a more pronounced phenotype in the Group 3 model. Together, these findings support the hypothesis that PP2A inhibition by PIPs is an important oncogenic mechanism in MB, and that PIPs may represent therapeutically actionable vulnerabilities.

Our findings are consistent with previous studies demonstrating that pharmacological re-activation of PP2A can inhibit MB growth ^24,34^. Pharmacological activation of PP2A with FTY720 was recently shown to reduce proliferation, migration, and invasion of Group 3 MB cells and suppress tumor growth in patient-derived xenograft models ^34^. More recently, pharmacological activation of PP2A was shown to synergize with metabolic agents and kinase inhibitors in both adult glioblastoma and pediatric MB models ^24^. Together, these findings show that pharmacological activation of PP2A exerts potent anti-tumor effects in MB.

However, our study significantly extends these observations, demonstrating that genetic disruption of CIP2A by independent CIP2A-targeting guide RNAs is sufficient to produce a pronounced antitumor phenotype in established tumors. Thereby, rather than relying on broad pharmacological activation of PP2A, targeting individual PIPs may provide an alternative and more specific approach to restoring tumor-suppressive PP2A phosphatase activity in cancer cells.

Several compounds have been reported to decrease CIP2A expression or interfere with CIP2A-associated signaling ^6^. However, these agents inhibit CIP2A indirectly and therefore the development of potent, selective, and mechanistically well-characterized direct CIP2A antagonists remains an important unmet need. A recent structural and biochemical study has provided an opportunity to address this limitation by identifying a druggable pocket of CIP2A adjacent to the homodimerization interface ^12^. Further, ORIC Pharmaceuticals has developed and patented mRNA splicing modifiers that inhibit CIP2A expression ^13^ and their lead compound ORIC-259 was recently announced to advance to clinical development. While CIP2A is an obvious therapy target in HRD cancers based on recent breakthrough discoveries ^14–17^ the data presented here provide the first direct evidence that CIP2A targeting in established tumors has very potent therapeutic activity also in non-HRD cancers, potentially widening the therapeutic indications for CIP2A inhibitors.

Beyond the direct effects of CIP2A loss on tumor growth, our study provides a novel indication that CIP2A may also influence the immune cell landscape of MB. CIP2A loss was associated with changes in immune cell populations, including myeloid cells, neutrophils, and NK cells.

These observations suggest that CIP2A may influence not only tumor growth but also the composition or increased immune cell accumulation within the MB tumor microenvironment. The immune findings are particularly interesting in the context of macrophages and NK cells, for which emerging immunotherapeutic strategies are being developed ^35–38^.

Together, these data demonstrate that both CIP2A and PME1 are MB oncoproteins and potential novel MB therapy targets. CIP2A’s novel role in regulating the MB immune landscape also suggests that further studies combining CIP2A targeting with immune modulation are warranted. Although CIP2A depletion altered immune-cell accumulation in xenograft tumors, these experiments were conducted in Nude mice. Further studies using immunocompetent models will be required to determine whether these changes contribute functionally to the antitumor response and to establish the involvement of adaptive immunity.

## Author Contributions

O.V.D. and J.W. designed the study and wrote the manuscript. S.B., M.P., and O.K. conducted the experiments. O.V.D. and R.H. performed mouse studies. J.L. and G.J. performed zebrafish experiments. N.G. analyzed proteomics. M.G. analysed MB TMAs. All authors read and approved the final version of the manuscript.

## Acknowledgements

The authors thank Docent Olli Tynninen for providing medulloblastoma TMAs. The authors acknowledge the services, instrumentation, and expert help from the Biocenter Finland infrastructure, especially Turku Bioimaging, Turku Proteomics, Cytometry Core, Zebrafish Core, Single Cell Omics Core, and Genome Editing Core Facilities at Turku Bioscience Centre. Further facilities and expertise were provided by the Turku Center for Disease Modelling at the University of Turku, and the Histology Core Facility at the Institute of Biomedicine, University of Turku. We thank Taina Kalevo-Mattila for the research assistance during the project.

## Supplementary information

Supplementary Materials and Methods. Supplementary Figures S1-S5.

Supplementary Table S1. Antibodies, oligos, siRNAs, and plasmids used in the study.

Supplementary Table S2. Phosphoproteomic data in s.c. xenografts DAOY CIP2A KO vs WT.

Supplementary Table S3. Significantly phosphorylated and dephosphorylated peptides in DAOY CIP2A KO vs WT.

Supplementary Table S4. Hallmark gene set enrichment analysis results for human and mouse datasets.

