## Supplementary material for "PP2A inhibitor proteins CIP2A and PME1 as medulloblastoma oncoproteins and therapy targets": Suppl. Figures S1 - S5

### Supplementary Fig. S1

**A**

**ANP32A**

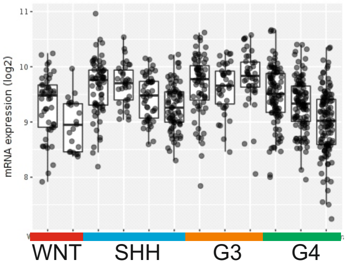


| | Sample_count | median | mad | mean | sd |
|---|---|---|---|---|---|
| WNT_alpha | 49 (6.42%) | 9.48 | 0.51 | 9.30 | 0.56 |
| WNT_beta | 21 (2.75%) | 8.96 | 0.59 | 8.96 | 0.46 |
| SHH_alpha | 65 (8.52%) | 9.76 | 0.47 | 9.63 | 0.51 |
| SHH_beta | 35 (4.59%) | 9.71 | 0.42 | 9.69 | 0.37 |
| SHH_gamma | 47 (6.16%) | 9.48 | 0.52 | 9.44 | 0.41 |
| SHH_delta | 76 (9.96%) | 9.26 | 0.42 | 9.27 | 0.43 |
| Group3_alpha | 67 (8.78%) | 9.78 | 0.48 | 9.67 | 0.55 |
| Group3_beta | 37 (4.85%) | 9.66 | 0.50 | 9.63 | 0.45 |
| Group3_gamma | 40 (5.24%) | 9.83 | 0.38 | 9.80 | 0.52 |
| Group4_alpha | 98 (12.84%) | 9.51 | 0.51 | 9.48 | 0.53 |
| Group4_beta | 109 (14.29%) | 9.33 | 0.48 | 9.32 | 0.48 |
| Group4_gamma | 119 (15.6%) | 9.02 | 0.62 | 9.00 | 0.59 |
| TOTAL | 763 | 9.45 | 0.56 | 9.40 | 0.56 |

**TIPRL**

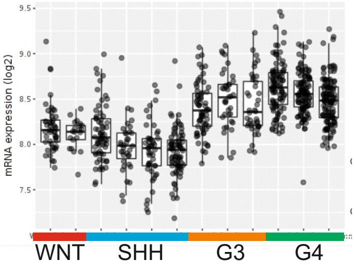


| | Sample_count | median | mad | mean | sd |
|---|---|---|---|---|---|
| WNT_alpha | 49 (6.42%) | 8.16 | 0.19 | 8.18 | 0.26 |
| WNT_beta | 21 (2.75%) | 8.14 | 0.13 | 8.11 | 0.16 |
| SHH_alpha | 65 (8.52%) | 8.08 | 0.26 | 8.13 | 0.30 |
| SHH_beta | 35 (4.59%) | 7.98 | 0.21 | 7.98 | 0.29 |
| SHH_gamma | 47 (6.16%) | 7.95 | 0.26 | 7.93 | 0.31 |
| SHH_delta | 76 (9.96%) | 7.94 | 0.23 | 7.93 | 0.27 |
| Group3_alpha | 67 (8.78%) | 8.37 | 0.27 | 8.39 | 0.28 |
| Group3_beta | 37 (4.85%) | 8.52 | 0.28 | 8.50 | 0.32 |
| Group3_gamma | 40 (5.24%) | 8.36 | 0.28 | 8.44 | 0.32 |
| Group4_alpha | 98 (12.84%) | 8.63 | 0.25 | 8.63 | 0.28 |
| Group4_beta | 109 (14.29%) | 8.56 | 0.21 | 8.56 | 0.23 |
| Group4_gamma | 119 (15.6%) | 8.48 | 0.25 | 8.48 | 0.26 |
| TOTAL | 763 | 8.32 | 0.39 | 8.33 | 0.37 |

**ENSA**

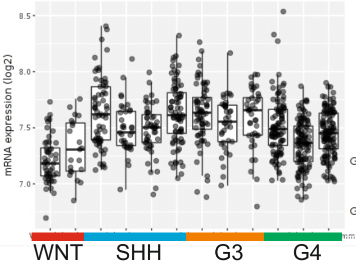


| | Sample_count | median | mad | mean | sd |
|---|---|---|---|---|---|
| WNT_alpha | 49 (6.42%) | 7.18 | 0.19 | 7.21 | 0.21 |
| WNT_beta | 21 (2.75%) | 7.31 | 0.32 | 7.32 | 0.26 |
| SHH_alpha | 65 (8.52%) | 7.62 | 0.35 | 7.64 | 0.31 |
| SHH_beta | 35 (4.59%) | 7.46 | 0.20 | 7.49 | 0.23 |
| SHH_gamma | 47 (6.16%) | 7.50 | 0.20 | 7.48 | 0.22 |
| SHH_delta | 76 (9.96%) | 7.61 | 0.29 | 7.63 | 0.28 |
| Group3_alpha | 67 (8.78%) | 7.64 | 0.21 | 7.63 | 0.27 |
| Group3_beta | 37 (4.85%) | 7.55 | 0.23 | 7.54 | 0.24 |
| Group3_gamma | 40 (5.24%) | 7.66 | 0.28 | 7.59 | 0.27 |
| Group4_alpha | 98 (12.84%) | 7.49 | 0.25 | 7.52 | 0.26 |
| Group4_beta | 109 (14.29%) | 7.36 | 0.22 | 7.36 | 0.22 |
| Group4_gamma | 119 (15.6%) | 7.45 | 0.24 | 7.45 | 0.20 |
| TOTAL | 763 | 7.48 | 0.26 | 7.49 | 0.27 |

**B**

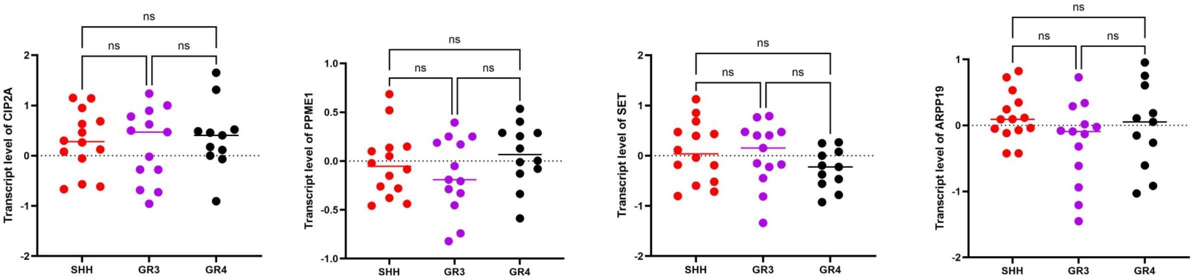


**C**

DAOY

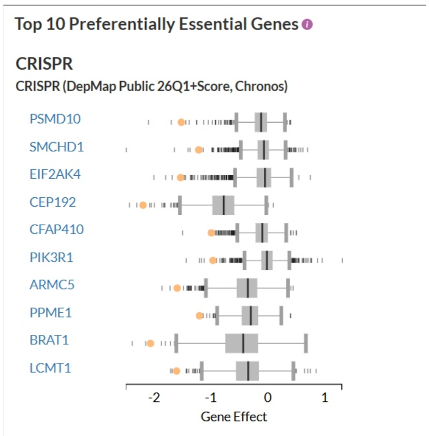


**Supplementary Fig. S1. Expression of PP2A inhibitor proteins across medulloblastoma molecular subgroups based on public datasets.**

**A.** mRNA expression levels of PP2A inhibitor proteins ANP32A, TIPRL, and ENSA across the four molecular subgroups of medulloblastoma in the Cavalli dataset. Plots were generated using GlioVis (https://gliovis.bioinfo.cnio.es/)

**B.** mRNA expression levels of PP2A inhibitor proteins CIP2A, PME1, SET, and ARPP19 across medulloblastoma molecular subgroups based on data reported by Archer et al. (2018). Two-way ANOVA.

**C.** Top 10 preferentially essential genes in DAOY cells revealed by CRISPR drop-out screen (DepMap Public 26Q1+Score, Chronos).

### Supplementary Fig. S2

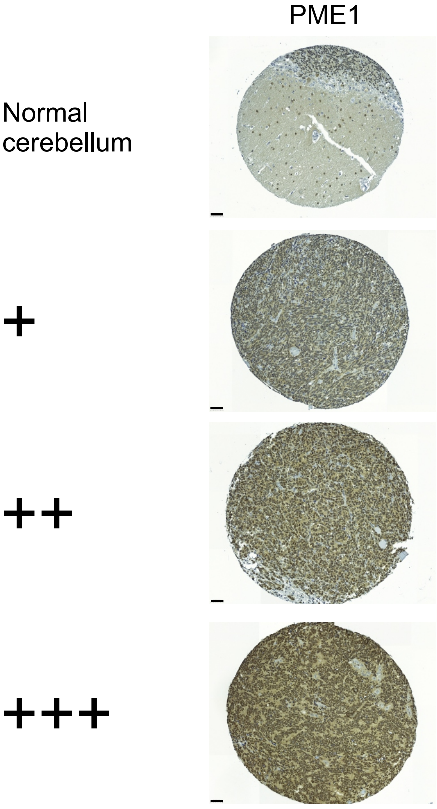


**Supplementary Fig. S2. PME1 immunohistochemical staining in the Finnish medulloblastoma tissue microarray cohort.** Representative images of PME1 immunohistochemical staining in medulloblastoma tissue microarrays (TMAs). PME1 staining intensity was scored as low (+), moderate (++), or high (+++) across the Finnish medulloblastoma TMA cohort (n = 33). Normal cerebellum tissue was included as a reference for PME1 expression. Scale bar, 50 µm.

### Supplementary Fig. S3

**A**

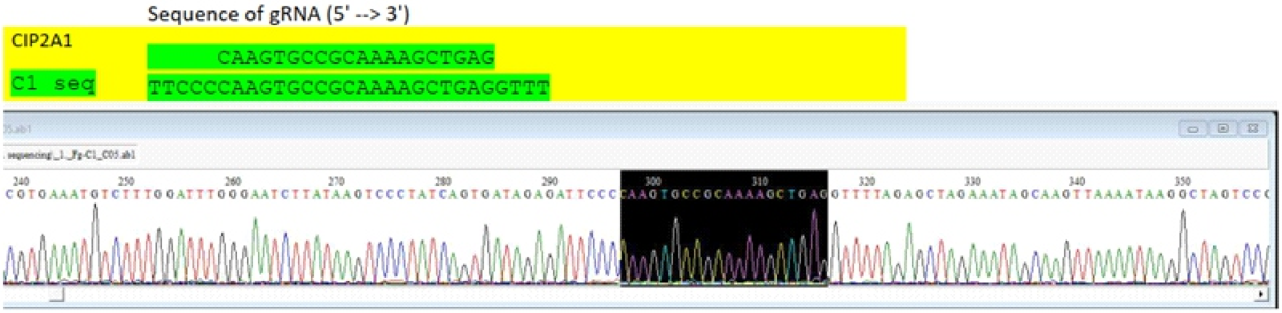


**B**

```
OD13 CLUSTAL O(1.2.0) multiple sequence alignment                                                                               Presence in %
NCBI_AC092693.8_284 WT   CCCATCTGTCCTCTACCCCAGAGCCTCTCACCTC CAAGTGCCGCAAAAGCT-GAGTGGCGTTCGCCTCTGACTTCACGGCTTTGTACTGACTGACAG   96   REFERENCE GENOME
ED2_CONTIG_293_p1        CCCATCTGTCCTCTACCCCAGAGCCTCTCACCTC CAAGTGCCGCAAAAGCTTGAGTGGCGTTCGCCTCTGACTTCACGGCTTTGTACTGACTGACAG   97   66.85%
ED2_CONTIG_292_p2        CCCATCTGTCCTCTACCCCAGAGCCTCTCACCTC CAAGTGCCGCAAAAGCT-GAGTGGCGTTCGCCTCTGACTTCACGGCTTTGTACTGACTGACAG   96   7.64%   no changes!!!
ED2_CONTIG_276_p3        CCCATCTGTCCTCTACCCCAGAGCCTCTCACCTC CAAGTGCCGCAAAAGC---------GTTCGCCTCTGACTTCACGGCTTTGTACTGACTGACAG   88   2.9%
ED2_CONTIG_279_p4        CCCATCTGTCCTCTACCCCAGAGCCTCTCACCTC CAAGTGCCGCAAAAG------TGGCGTTCGCCTCTGACTTCACGGCTTTGTACTGACTGACAG   91   2.17%
ED2_CONTIG_281_p5        CCCATCTGTCCTCTACCCCAGAGCCTCTCACCTC CAAGTGCCGCAAAA----GAGTGGCGTTCGCCTCTGACTTCACGGCTTTGTACTGACTGACAG   93   2%
ED2_CONTIG_268_p6        CCCATCTGTCCTCTACCCCAGAGCCTCTCACCTC CAAG-----------------TGGCGTTCGCCTCTGACTTCACGGCTTTGTACTGACTGACAG   80   1.07%
ED2_CONTIG_270_p7        CCCATCTGTCCTCTACCCCAGAGCCTCTCACCTC CAAGTGCCGCAAAAG---------------CCTCTGACTTCACGGCTTTGTACTGACTGACAG   82   1.05%
ED2_CONTIG_282_p8        CCCATCTGTCCTCTACCCCAGAGCCTCTCACCTC CAAGTGCCGCAAAA---TGAGTGGCGTTCGCCTCTGACTTCACGGCTTTGTACTGACTGACAG   94   1.05%
ED2_CONTIG_278_p9        CCCATCTGTCCTCTACCCCAGAGCCTCTCACCTC CAAGTGCCGC-------TGAGTGGCGTTCGCCTCTGACTTCACGGCTTTGTACTGACTGACAG   90   0.74%
ED2_CONTIG_283_p10       CCCATCTGTCCTCTACCCCAGAGCCTCTCACCTC CAAGTGCCGCAAAAGCAC--TTGGCGTTCGCCTCTGACTTCACGGCTTTGTACTGACTGACAG   95   0.71%
ED2_CONTIG_292_p11       CCCATCTGTCCTCTACCCCAGAGCCTCTCACCTC CAAGTGCCGCAAAAGCACTTGGAGTGGCGTTCGCCTCTGACTTCACGGCTTTGTACTGACTGACAG 100  0.65%
ED2_CONTIG_292_p12       CCCATCTGTCCTCTACCCCAGAGCCTCTCACCTC CAAGTGCCGCAAAAGCA-GAGTGGCGTTCGCCTCTGACTTCACGGCTTTGTACTGACTGACAG   96   0.62%
ED2_CONTIG_281_p13       CCCATCTGTCCTCTACCCCAGAGCCTCTCACCTC CAAGTGCCGCAAA----TGAGTGGCGTTCGCCTCTGACTTCACGGCTTTGTACTGACTGACAG   93
ED2_CONTIG_277_p14       CCCATCTGTCCTCTACCCCAGAGCCTCTCACCTC CAAGTGCCGCAAAAGCT--------GTTCGCCTCTGACTTCACGGCTTTGTACTGACTGACAG   89
ED2_CONTIG_263_p15       CCCATCTGTCCTCTACCCCAGAGCCTCTCACCTC CAA----------------------GTTCGCCTCTGACTTCACGGCTTTGTACTGACTGACAG   75
ED2_CONTIG_283_p16       CCCATCTGTCCTCTACCCCAGAGCCTCTCACCTC CAAGTGCCGCAAAAG--TCAGTGGCGTTCGCCTCTGACTTCACGGCTTTGTACTGACTGACAG   95
ED2_CONTIG_261_p17       CCCATCTGTCCTCTACCCCAGAGCCTCTCACCTC CAAGTGCC------------------------TCTGACTTCACGGCTTTGTACTGACTGACAG   73
ED2_CONTIG_268_p18       CCCATCTGTCCTCTACCCCAGAGCCTCTCACCTC CAAGTGCCG-----------------TTCGCCTCTGACTTCACGGCTTTGTACTGACTGACAG   80
ED2_CONTIG_292_p19       CCCATCTGTCCTCTACCCCAGAGCCTCTCACCTC CAAGTGCCGCAAAAGTCAGAGTGGCGTTCGCCTCTGACTTCACGGCTTTGTACTGACTGACAG   97
ED2_CONTIG_264_p20       CCCATCTGTCCTCTACCCCAGAGCCTCTCACCTC CAAGTGCCGC---------------------CTCTGACTTCACGGCTTTGTACTGACTGACAG   76
ED2_CONTIG_279_p21       CCCATCTGTCCTCTACCCCAGAGCCTCTCACCTC CAAGTGCCGCA------TGAGTGGCGTTCGCCTCTGACTTCACGGCTTTGTACTGACTGACAG   91
ED2_CONTIG_282_p22       CCCATCTGTCCTCTACCCCAGAGCCTCTCACCTC CAAGTGCCGCAAAAGC---AGTGGCGTTCGCCTCTGACTTCACGGCTTTGTACTGACTGACAG   94
ED2_CONTIG_269_p23       CCCATCTGTCCTCTACCCCAGAGCCTCTCACCTC ----------------CTGAGTGGCGTTCGCCTCTGACTTCACGGCTTTGTACTGACTGACAG   81
ED2_CONTIG_280_p24       CCCATCTGTCCTCTACCCCAGAGCCTCTCACCTC CAAGTGCCGCAA-----TGAGTGGCGTTCGCCTCTGACTTCACGGCTTTGTACTGACTGACAG   92
ED2_CONTIG_283_p25       CCCATCTGTCCTCTACCCCAGAGCCTCTCACCTC CAAGTGCCGCAAAAG--TGAGTGGCGTTCGCCTCTGACTTCACGGCTTTGTACTGACTGACAG   95
ED2_CONTIG_272_p26       CCCATCTGTCCTCTACCCCAGAGCCTCTCACCTC CAAGT-------------GAGTGGCGTTCGCCTCTGACTTCACGGCTTTGTACTGACTGACAG   84
ED2_CONTIG_290_p27       CCCATCTGTCCTCTACCCCAGAGCCTCTCACCTC CAAGTGCCGCAAAAGCTTGAGTGGCGTTCGCCTCTGACTTCACGGCTTTGTACTGACTGACAG   97
ED2_CONTIG_270_p28       CCCATCTGTCCTCTACCCCAGAGCCTCTCACCTC CAAGTGCCGC---------------GTTCGCCTCTGACTTCACGGCTTTGTACTGACTGACAG   82
ED2_CONTIG_279_p29       CCCATCTGTCCTCTACCCCAGAGCCTCTCACCTC CAAGTGCCGCAAAAGC------GGCGTTCGCCTCTGACTTCACGGCTTTGTACTGACTGACAG   91
ED2_CONTIG_290_p30       CCCATCTGTCCTCTACCCCAGAGCCTCTCACCTC CAAGTGCCGCAAAAGCTTGAGTGGCGTTCGCCTCTGACTTCACGGCTTTGTACTGACTGACAG   97
ED2_CONTIG_271_p31       CCCATCTGTCCTCTACCCCAGAGCCTCTCACCTC CAAGTGCCGCAAAAGCT--------------CTCTGACTTCACGGCTTTGTACTGACTGACAG   83
ED2_CONTIG_277_p32       CCCATCTGTCCTCTACCCCAGAGCCTCTCACCTC CAAGTGCCG--------TGAGTGGCGTTCGCCTCTGACTTCACGGCTTTGTACTGACTGACAG   89
ED2_CONTIG_275_p33       CCCATCTGTCCTCTACCCCAGAGCCTCTCACCTC CAAGTGC----------TGAGTGGCGTTCGCCTCTGACTTCACGGCTTTGTACTGACTGACAG   87
ED2_CONTIG_283_p34       CCCATCTGTCCTCTACCCCAGAGCCTCTCACCTC CAAGTGCCGCAAAAGC--GAGTGGCGTTCGCCTCTGACTTCACGGCTTTGTACTGACTGACAG   95
ED2_CONTIG_276_p35       CCCATCTGTCCTCTACCCCAGAGCCTCTCACCTC CAAGTGCC---------TGAGTGGCGTTCGCCTCTGACTTCACGGCTTTGTACTGACTGACAG   88
ED2_CONTIG_269_p36       CCCATCTGTCCTCTACCCCAGAGCCTCTCACCTC CAAGTGCCGCAAAAGCT----------------CTGACTTCACGGCTTTGTACTGACTGACAG   81
ED2_CONTIG_292_p37       CCCATCTGTCCTCTACCCCAGAGCCTCTCACCTC CAAGTGCCGCAAAAGCACTTGAGTGGCGTTCGCCTCTGACTTCACGGCTTTGTACTGACTGACAG99
ED2_CONTIG_278_p38       CCCATCTGTCCTCTACCCCAGAGCCTCTCACCTC CAAGTGCCGCA-------GAGTGGCGTTCGCCTCTGACTTCACGGCTTTGTACTGACTGACAG   90
ED2_CONTIG_275_p39       CCCATCTGTCCTCTACCCCAGAGCCTCTCACCTC CAAGTGCC----------GAGTGGCGTTCGCCTCTGACTTCACGGCTTTGTACTGACTGACAG   87
ED2_CONTIG_276_p40       CCCATCTGTCCTCTACCCCAGAGCCTCTCACCTC CAAGTGCCGCA---------GTGGCGTTCGCCTCTGACTTCACGGCTTTGTACTGACTGACAG   88
ED2_CONTIG_290_p41       CCCATCTGTCCTCTACCCCAGAGCCTCTCACCTC CAAGTGCCGCAAAAGCTTGAGTGGCGTTCGCCTCTGACTTCACGGCTTTGTACTGACTGACAG   97
ED2_CONTIG_251_p42       CCCATCTGTCCTCTACCCCAGAGCCTCTCACCTC ----------------------------------TGACTTCACGGCTTTGTACTGACTGACAG   63
ED2_CONTIG_279_p43       CCCATCTGTCCTCTACCCCAGAGCCTCTCACCTC CAAGTGCCGCAA------GAGTGGCGTTCGCCTCTGACTTCACGGCTTTGTACTGACTGACAG   91
ED2_CONTIG_273_p44       CCCATCTGTCCTCTACCCCAGAGCCTCTCACCTC CAAGTGCCGCAAAAGCT------------GCCTCTGACTTCACGGCTTTGTACTGACTGACAG   85
ED2_CONTIG_282_p45       CCCATCTGTCCTCTACCCCAGAGCCTCTCACCTC CAAGTGCCGCAAAAGCACTT---GCGTTCGCCTCTGACTTCACGGCTTTGTACTGACTGACAG   94
ED2_CONTIG_274_p46       CCCATCTGTCCTCTACCCCAGAGCCTCTCACCTC CAAGTG-----------TGAGTGGCGTTCGCCTCTGACTTCACGGCTTTGTACTGACTGACAG   86
ED2_CONTIG_255_p47       CCCATCTGTCCTCTACCCCAGAGCCTCTCACCTC CAAGTG------------------------------ACTTCACGGCTTTGTACTGACTGACAG   67
ED2_CONTIG_275_p48       CCCATCTGTCCTCTACCCCAGAGCCTCTCACCTC CAAGTGCCGCAAAAGCT          TCGCCTCTGACTTCACGGCTTTGTACTGACTGACAG   87
ED2_CONTIG_290_p49       CCCATCTGTCCTCTACCCCAGAGCCTCTCACCTC CAAGTGCCGCAAAAGCTTGAGTGGCGTTCGCCTCTGACTTCACGGCTTTGTACTGACTGACAG   97
ED2_CONTIG_267_p50       CCCATCTGTCCTCTACCCCAGAGCCTCTCACCTC CAAGTGCCGCAAAAGCT------------------GACTTCACGGCTTTGTACTGACTGACAG   79
                         **********************************                                     ***************************
```

**Supplementary Fig. S3. Validation of the doxycycline-inducible gRNA platform targeting exon 1 of CIP2A.**

**A.** Sanger DNA sequencing analysis of the FgH1tUTG plasmid confirming the presence of the sgRNA targeting exon 1 of CIP2A (5′-CAAGTGCCGCAAAAGCTGAG-3′).

**B.** Sequencing analysis of human CIP2A exon 1 target alleles in DAOY single-cell clone 13 following doxycycline treatment. The wild-type CIP2A sequence is shown in the top line. DNA sequence changes are highlighted in black, and the PAM sequence is highlighted in yellow. Sequencing analysis was performed by the MGH CCIB DNA Core.

### Supplementary Fig.S4

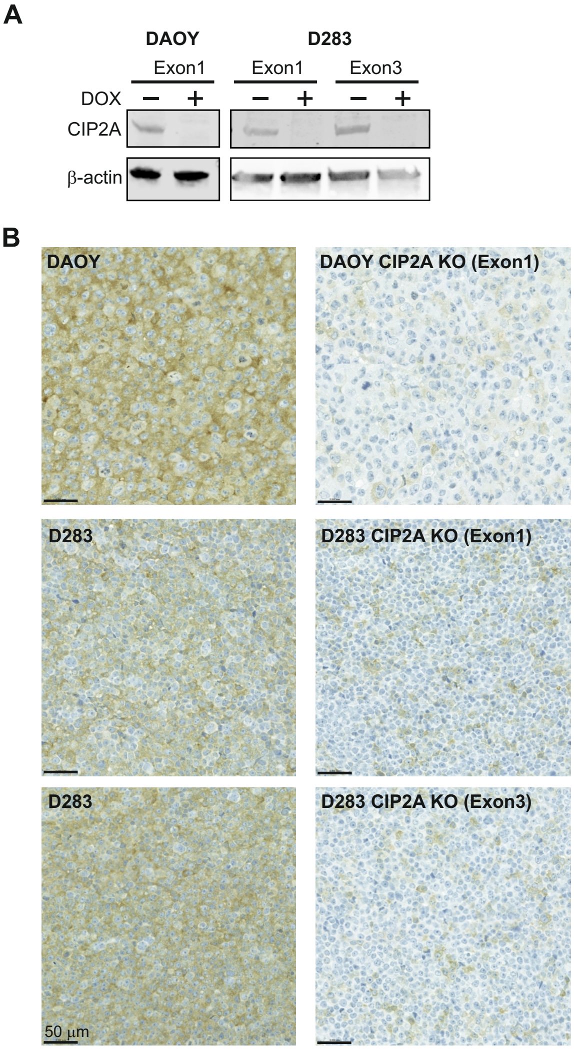


**Supplementary Fig. S4. Validation of CIP2A immunohistochemical staining in medulloblastoma cell microarrays (CMAs).**

**A.** Immunoblot analysis of CIP2A protein levels in DAOY and D283 cells. CIP2A deletion was induced by treatment with doxycycline (1 µg/mL) for 72 h.

**B.** Representative images of CIP2A immunohistochemical (IHC) staining in medulloblastoma cells arranged in CMAs. Scale bar, 50 µm.

### Supplementary Fig. S5

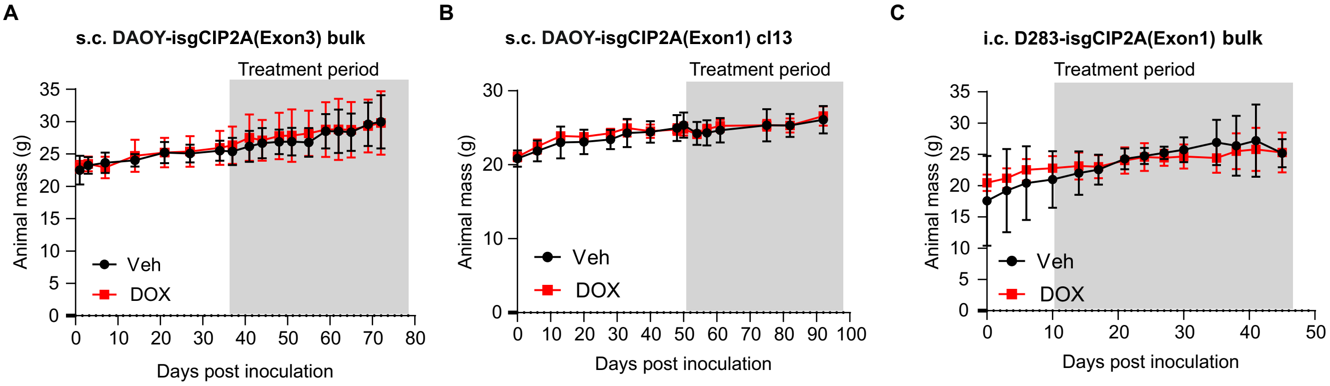


**Supplementary Fig. S5. Body weight measurements in mice during treatment.** Body weights of mice bearing subcutaneous (s.c.) DAOY/Cas9-isgCIP2A (Exon 3) bulk cells **(A)**, s.c. DAOY/Cas9-isgCIP2A (Exon 1) clone 13 cells **(B)**, or intracranial (i.c.) D283/Cas9-isgCIP2A (Exon 1) bulk cells **(C)** during the indicated treatment periods. Vehicle or doxycycline (DOX; 2 mg/mL) was provided in the drinking water. Data are presented as mean ± SD.
